# Paradoxical differences between kinase inhibition and protein degradation in signaling networks

**DOI:** 10.64898/2026.12.19.775453

**Authors:** Sudhakaran Prabakaran

**Affiliations:** NonExomics, Inc., 2 Simon Willard Road, Acton, Massachusetts, United States of America; Department of Chemistry & Chemical Biology, College of Science, Northeastern University, Boston, Massachusetts, United States of America

## Abstract

Mathematical and statistical models of intracellular signaling commonly represent small-molecule kinase inhibitors, allosteric modulators, targeted protein degraders (PROTACs), and CRISPR gene knockouts as equivalent reductions in the catalytic activity of a target enzyme. In experiments, however, applying these different perturbations to the same kinase often leads to opposite changes in phosphorylation and different effects on cell survival. Extending an earlier experimental and mathematical analysis of reconstituted phosphorylation cycles, we formulate and analyze a mass-action model that compares reversible inhibitor binding with removal of the target protein. Because a reversible inhibitor leaves total protein concentration unchanged, drug-bound kinase complexes accumulate in the cell. These complexes can protect activation-loop residues from phosphatases and sequester shared phosphatases or adaptor proteins that protein degradation releases. Extending the steady-state equations to two-site phosphorylation and docking-site competition yields a five-parameter rational dose–response function. Across 636,253 phosphoproteomic dose–response profiles in decryptM, this function identifies 10,453 biphasic responses, 98.7% of which are missed by standard monotonic Hill curves. Across paired degrader and inhibitor datasets for AKT, BTK, and CDK6, 302 cancer cell lines, and 285 kinase inhibitors in DepMap, enzyme and scaffold sequestration accounts for pathway sign reversals and identifies endogenous PP2A inhibition (ENSA) and lanosterol synthase (LSS) as predictors of when AKT degradation kills tumor cells that catalytic inhibitors only arrest.

**Author summary:** Signaling kinases in human cells can be perturbed in several ways. A small-molecule drug can block the catalytic pocket, an allosteric compound can prevent kinase activation, a targeted protein degrader (PROTAC) can remove the protein from the cell, or CRISPR can delete the gene. Computational analyses of drug screens and perturbation experiments usually treat all of these interventions as simple reductions in enzyme activity. By writing out and solving the mass-action differential equations for kinase, substrate, and phosphatase cycles, we show why different perturbations to the same kinase often produce opposite results. An inhibited kinase remains physically present in the cell: drug binding can protect its phosphorylation sites from phosphatases, causing measured kinase phosphorylation to increase while substrate phosphorylation falls, and can tie up shared phosphatases and protein scaffolds that degradation releases. When substrates contain two phosphorylation sites or a shared docking motif, partial kinase inhibition also produces bell-shaped and U-shaped dose responses that standard sigmoidal curves miss. Testing these predictions across public phosphoproteomic and cancer cell viability datasets recovers over ten thousand non-monotonic signaling curves and identifies cellular markers showing when degrading a kinase kills cancer cells that catalytic inhibitors only arrest.

## Introduction

Mathematical models in molecular and cellular biology often represent intracellular signaling pathways as modular components linked by positive (activating) and negative (inhibitory) arrows [1, 26]. Because detailed kinetic rate constants are rarely known in intact cells, pathway connections and drug mechanisms are commonly inferred from perturbation experiments using small-molecule kinase inhibitors, allosteric compounds, heterobifunctional protein degraders (PROTACs and molecular glues), or CRISPR and RNAi genetic knockdowns [1–9]. Quantitative analyses of these experiments usually assume that all perturbations directed against the same target kinase reduce a single scalar activity: dose–response phosphoproteomic screens fit phosphorylation changes to monotonic four-parameter Hill curves [10], and functional-genomic screens benchmark drug specificity by correlating small-molecule viability profiles with CRISPR gene knockout scores across cancer cell panels [11, 12].

Experimental comparisons of these interventions on the same kinase frequently contradict that assumption. ATP-competitive inhibitors of AKT (ipatasertib and capivasertib/AZD5363) lock the phosphorylated enzyme into a conformation resistant to phosphatases, increasing measured AKT phosphorylation up to 20-fold while downstream substrate phosphorylation decreases [2, 3]. In contrast, allosteric PH-domain inhibitors (MK-2206) and CRBN-recruiting AKT degraders (INY-03-041 and INY-05-040) eliminate target phosphorylation or target protein and produce stronger growth arrest [9, 13]. Monomer-selective RAF inhibitors increase ERK phosphorylation and proliferation in RAS-mutant cells [4–6]. Catalytically inactive BTK resistance mutants (BTK-L528W) maintain B-cell receptor signaling through non-catalytic protein interactions until the mutant protein is removed by a BTK degrader [14]. Selective CDK6 degraders (BSJ-03-123) likewise overcome palbociclib resistance in CDK6-high solid tumors [15, 30] while producing almost the same downstream response as palbociclib in CDK6-dependent multiple myeloma [16].

### Perturbation approaches in signaling and pharmacology

A common principle underlies reverse-engineering and target-validation methods: to determine the directed effect of a kinase *Y* on a measured component *X*, one applies a biochemical or genetic perturbation to *Y* and measures the steady-state change in *X* [1, 25]. In an earlier experimental and theoretical study of an in vitro reconstituted Raf/Mek/Erk cascade, we asked whether the inferred sign of interaction between two proteins can depend on how the node is perturbed [1]. Even in that minimal system without feedback loops, increasing phosphatase concentration and changing total substrate concentration yielded opposite inferences (*Y*→*X* versus *Y*⊣*X*) because standard proteomic assays (mass spectrometry, reverse-phase protein arrays [RPPA], and Western blotting) denature non-covalent enzyme–substrate complexes during cell lysis and measure the sum of free and bound phosphorylated protein [1].

That 2014 analysis held total kinase concentrations constant and used a mutated single-site substrate (Erk-T188V) so that steady-state responses remained monotonic [1]. Here we extend that mass-action framework to compare reversible drug binding against physical removal of the target protein across shared phosphatases, adaptor proteins, wild-type multisite substrates, and feedback networks. We then test the predictions of the model across seven public human proteomic, transcriptomic, and cancer cell viability datasets.

## Results

### Modeling catalytic inhibition and target protein removal

To understand why inhibiting a kinase and degrading it can produce opposite observations, we begin with the enzymatic reactions of a single covalent-modification cycle coupled to a reversible active-site inhibitor I (Fig 1a, left):

**Fig 1.**
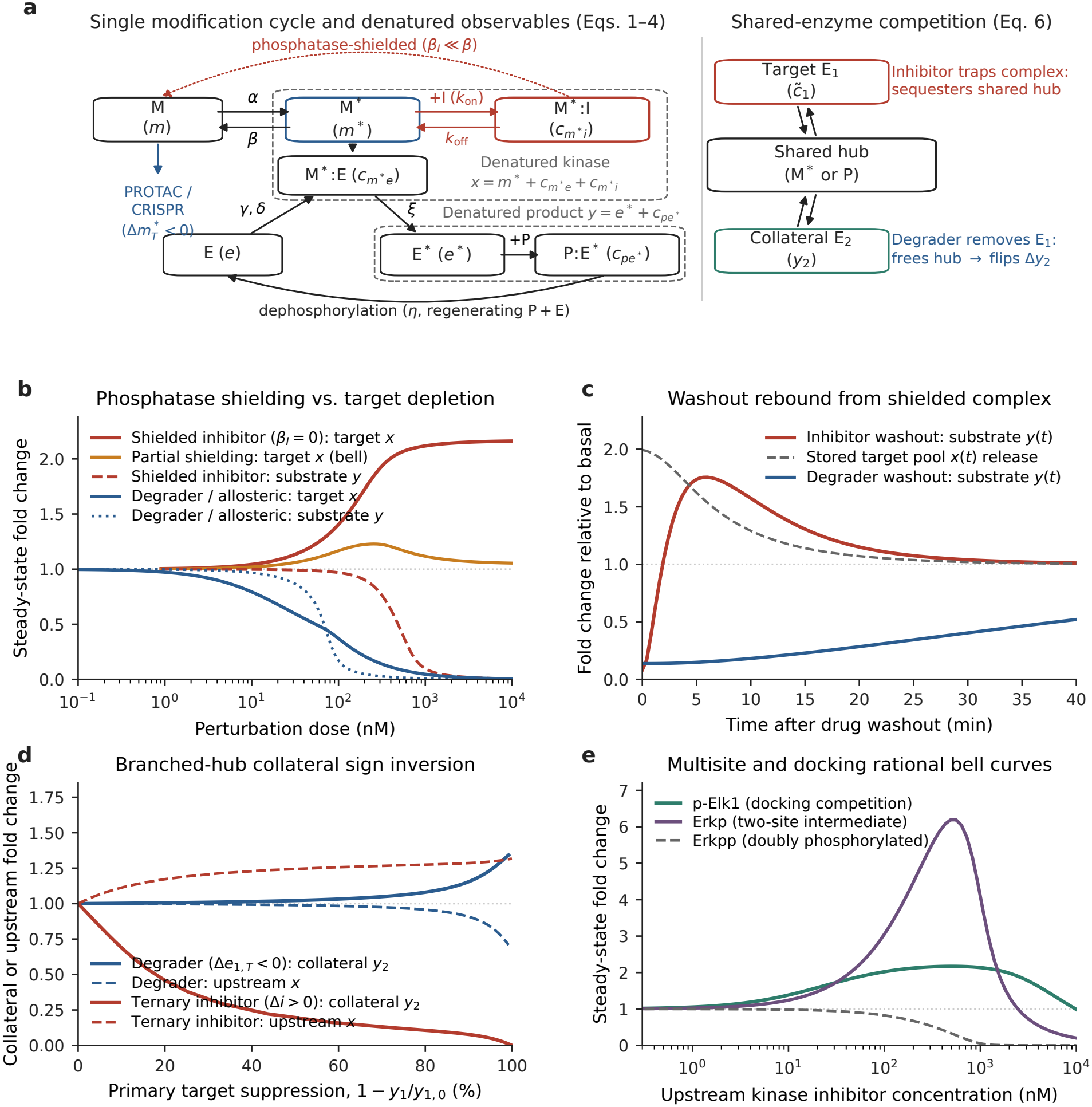
Mass-action reaction network and analytical regimes comparing reversible inhibition with protein depletion. (**a**) Elementary reactions of a single covalent-modification cycle coupled to an active-site inhibitor I or protein depletion (left, Eqs. 1–4; dashed boxes indicate the pooled phosphorylated species *x* and *y* measured after denaturing lysis) and competition between primary target E_1_ and collateral branch E_2_ for a shared enzyme (right, Eq. 6). (**b**) Steady-state solutions of Eq. (2) showing measured target phosphorylation *x*(*i*_*T*_ ) and substrate phosphorylation *y*(*i*_*T*_ ) under complete phosphatase protection (*β*_*I*_ = 0, 2.16× increase in *x*), partial protection (1.23× bell-shaped curve), and protein depletion or allosteric blockade (Theorem 1). (**c**) Time-course integration of Eq. (2) after rapid drug washout (*k*_off_ ≫ *β*): dissociation of stored 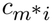 produces a 1.76× transient overshoot in *y*(*t*), whereas recovery after protein degradation rises monotonically from below (Corollary 1b). (**d**) Steady-state solutions of Eq. (6) plotted at matched suppression of primary output 1−*y*_1_/*y*_1,0_: depleting E_1_ (Δ*e*_1,*T*_ < 0) increases collateral phosphorylation *y*_2_ and lowers upstream *x*, whereas trapping the E_1_ complex (Δ*i* > 0) reverses both signs (Theorem 2). (**e**) Steady-state dose responses under upstream kinase inhibition for a two-site distributive intermediate (Erkp) and a D-site docking substrate (p-Elk1), both following the degree-2 rational function *M*_2_ (Eq. 7) while doubly phosphorylated Erkpp decreases monotonically.

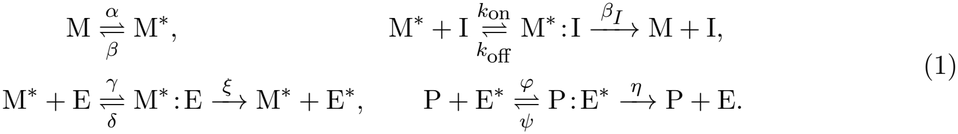

The letters *α, β, γ, δ, ξ, φ, ψ, η, k*_on_, *k*_off_, and *β*_*I*_ denote positive rate constants (with *β*_*I*_ ≥0). In this reaction scheme, the target kinase interconverts between its unphosphorylated inactive form M and its phosphorylated active form M^∗^ at upstream activation rate *α* and dephosphorylation rate *β* [1]. Free active kinase M^∗^ binds unphosphorylated substrate E to form the intermediate complex M^∗^ : E and catalyzes formation of phosphorylated product E^∗^, while phosphatase P binds E^∗^ via P: E^∗^ and restores E. A reversible inhibitor I binds M^∗^ to form the catalytically inactive complex M^∗^ : I, within which the kinase activation loop is dephosphorylated at rate *β*_*I*_ relative to the free dephosphorylation rate *β*.

We assume that protein synthesis and degradation occur on timescales slower than enzymatic equilibration, unless a targeted degrader or genetic knockout reduces the total target pool. Using lowercase letters for molar concentrations (*m* = [M], *m*^∗^ = [M^∗^], *i* = [I], 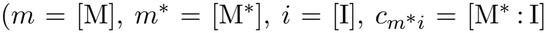, *e* = [E], 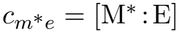, *e*^∗^ = [E^∗^], *p* = [P], and 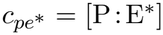) without quasi-steady-state approximations, the mass-action ordinary differential equations for Eq. (1) are

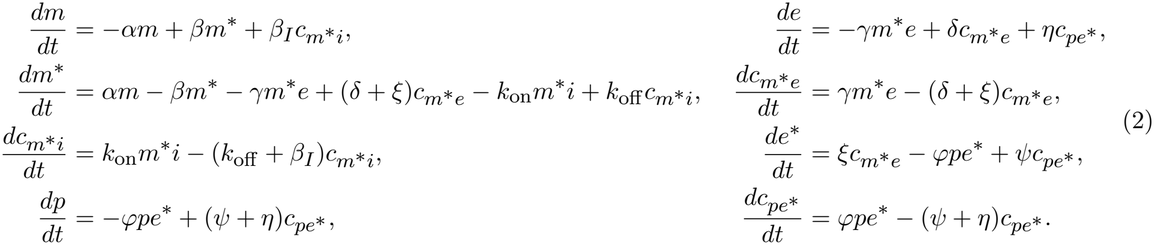

Four conservation relations hold along all trajectories of Eq. (2):

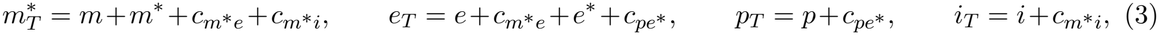

where 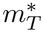, *e*_*T*_, *p*_*T*_, and *i*_*T*_ denote the total concentrations of target kinase, substrate, phosphatase, and inhibitor in any free or bound form. Adding a reversible active-site inhibitor increases *i*_*T*_ at constant 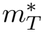, an allosteric compound that blocks upstream activation lowers *α* at constant 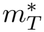, and a PROTAC degrader or CRISPR knockout reduces 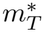 directly 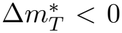 at *i*_*T*_ = 0). Because denaturing cell lysis breaks apart non-covalent complexes before tryptic digestion or antibody binding, the measured phosphorylated target kinase *x* and measured phosphorylated product *y* sum free and bound species (dashed boxes in Fig 1a):

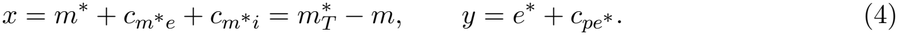

Suppose that the system in Eqs. (1)–(4) is allowed to reach steady state and *x* and *y* are measured across increasing concentrations of inhibitor *i*_*T*_ (details and proofs are given in Materials and methods and Sections S1 and S2 in S1 Text). For fixed (*e*_*T*_, *p*_*T*_ ), both 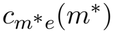 (*m*^∗^) and *y*(*m*^∗^) increase strictly with free active kinase *m*^∗^, with positive slope 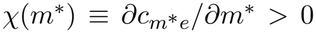 rising toward *e*_*T*_ /*K*_*M*_ (*K*_*M*_ = (*δ* + *ξ*)/*γ*) as *m*^∗^ → 0^+^ (Lemma 1). Increasing total inhibitor *i*_*T*_ always decreases free active kinase *m*^∗^ and downstream product phosphorylation *y* (*∂y/∂i*_*T*_ < 0). Setting *dm/dt* = 0 in Eq. (2), however, gives 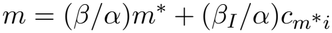, and differentiating 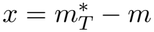 yields

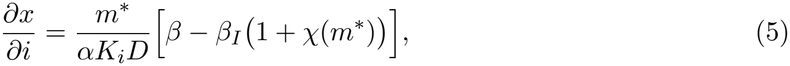

where *K*_*i*_ = (*k*_off_ + *β*_*I*_)/*k*_on_ and *D* = 1 + *β/α* + *χ*(*m*^∗^) + (1 + *β*_*I*_/*α*)(*i/K*_*i*_) > 0 (Theorem 1).

An intuitive interpretation of Eq. (5) is as follows. When inhibitor binding protects the phosphorylated activation loop from phosphatases (*β*_*I*_ ≪ *β*, as shown crystallographically for ATP-competitive AKT inhibitors [2, 3]), kinase molecules are drawn out of the unphosphorylated pool *m* into the drug-bound complex 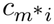. Because denaturing lysis releases 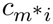 into the measured phosphorylated pool 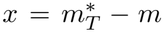, measured target phosphorylation *x* increases with drug dose even as free active *m*^∗^ and substrate phosphorylation *y* fall (Fig 1b; Table 1). In contrast, blocking upstream activation (Δ*α*< 0) or depleting the protein 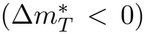 reduces both *x* and *y*. At intermediate protection ratios 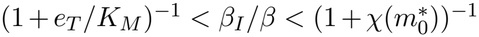, *x*(*i*_*T*_ ) rises at low inhibitor doses and falls at high doses as substrate complexes dissociate. Furthermore, if extracellular drug is washed out rapidly (*k*_off_ ≫ *β*), the accumulated 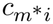 pool dissociates directly into free active *m*^∗^ faster than phosphatases can dephosphorylate it, causing a transient overshoot in substrate phosphorylation *y*(*t*) above baseline that cannot occur when 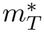 recovers slowly by protein resynthesis after degradation (Fig 1c; Corollary 1b).

**Table 1.**
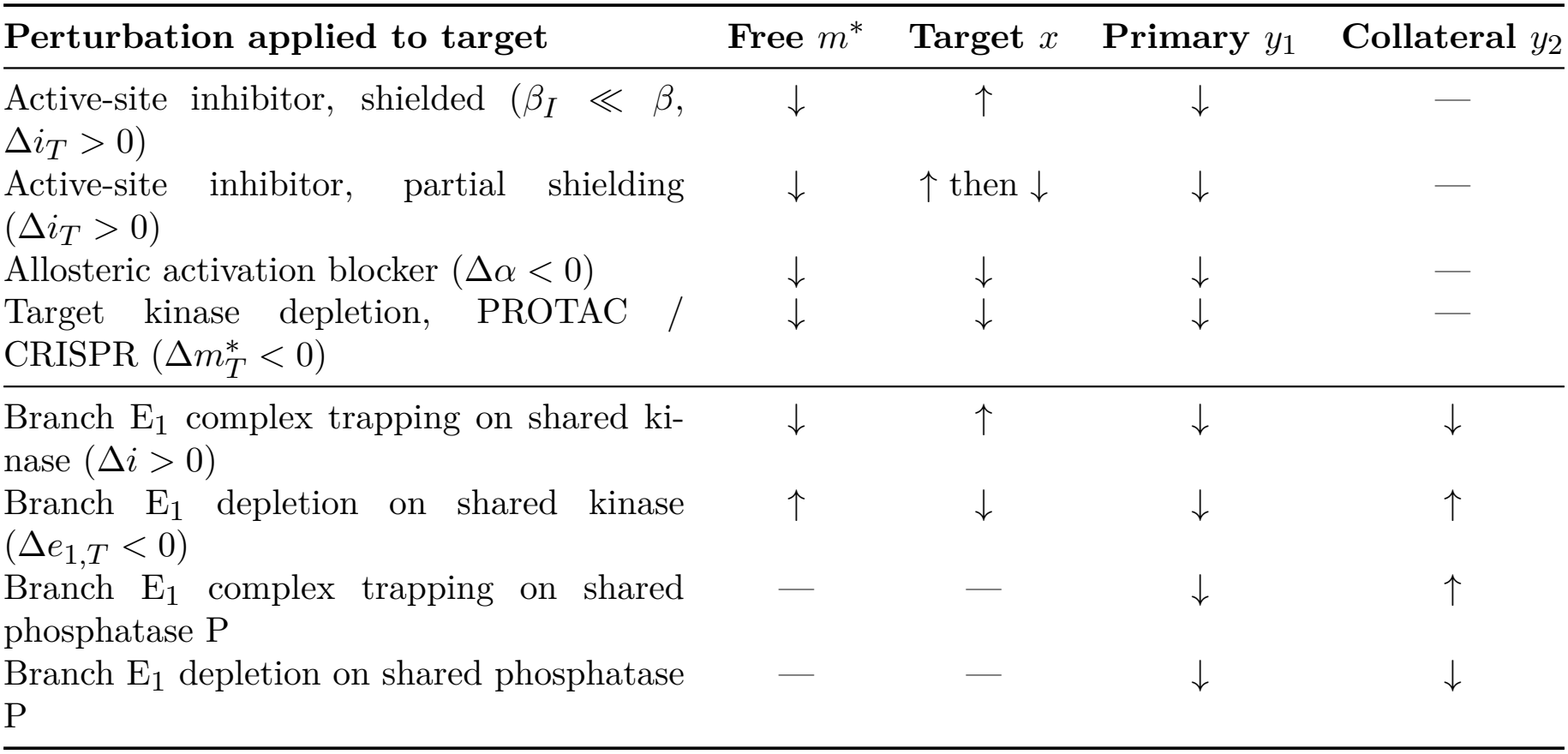
Predicted steady-state directions of change for free and measured species under different perturbations to the same target (Theorems 1 and 2).

| **Perturbation applied to target** | **Free** *m*<sup>\*</sup> | **Target** *x* | **Primary** *y*<sub>1</sub> | **Collateral** *y*<sub>2</sub> |
|---|---|---|---|---|
| Active-site inhibitor, shielded (*β*<sub>*I*</sub> ≪ *β*, Δ*i*<sub>*T*</sub> > 0) | ↓ | ↑ | ↓ | — |
| Active-site inhibitor, partial shielding (Δ*i*<sub>*T*</sub> > 0) | ↓ | ↑ then ↓ | ↓ | — |
| Allosteric activation blocker (Δ*α* < 0) | ↓ | ↓ | ↓ | — |
| Target kinase depletion, PROTAC / CRISPR (Δ*m*<sup>\*</sup><sub>*T*</sub> < 0) | ↓ | ↓ | ↓ | — |
| Branch E<sub>1</sub> complex trapping on shared ki-nase (Δ*i* > 0) | ↓ | ↑ | ↓ | ↓ |
| Branch E<sub>1</sub> depletion on shared kinase (Δ*e*<sub>1,*T*</sub> < 0) | ↑ | ↓ | ↓ | ↑ |
| Branch E<sub>1</sub> complex trapping on shared phosphatase P | — | — | ↓ | ↑ |
| Branch E<sub>1</sub> depletion on shared phosphatase P | — | — | ↓ | ↓ |

Opposite-signed responses also arise downstream when a target protein competes with a second pathway for a shared enzyme or scaffold (Fig 1a, right). Suppose active kinase M^∗^ phosphorylates two substrates, E_1_ (primary target) and E_2_ (collateral branch), which are dephosphorylated by independent phosphatases P_1_ and P_2_. Conservation of the shared kinase in Eq. (3) becomes

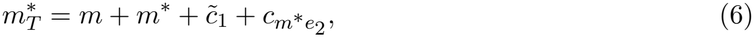

where 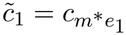 under protein depletion (Δ*e*_1,*T*_ < 0) or reduced catalytic turnover (Δ*ξ*_1_ < 0), and 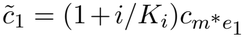 when an inhibitor traps the ternary complex. Although all three interventions reduce primary output *y*_1_, solving the steady-state equations shows that removing E_1_ (Δ*e*_1,*T*_ < 0) releases *m*^∗^ to phosphorylate E_2_ (Δ*y*_2_ > 0, Δ*x*< 0), whereas slowing catalysis or trapping 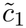 ties up *m*^∗^ and decreases *y*_2_ (Δ*y*_2_ < 0, Δ*x* > 0; Fig 1d and Table 1; Theorem 2 in Materials and methods). By the same conservation argument, if phosphorylated 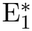 and 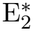 compete for a limiting phosphatase P 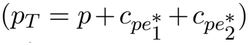, depleting E_1_ frees phosphatase and reduces collateral phosphorylation (Δ*y*_2_ < 0), whereas accumulating phosphatase-bound 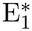 sequesters P and elevates *y*_2_ (Δ*y*_2_ > 0; Theorem 2b). The magnitude of this collateral shift is proportional to the fraction of the shared enzyme bound by E_1_ prior to perturbation; when E_1_ sequesters very little of the shared pool or is buffered by a more abundant paralog, inhibiting and degrading E_1_ produce the same downstream response.

Finally, in our 2014 in vitro experiments [1], threonine-188 of Erk was mutated to valine (Erk-T188V) so that phosphorylation occurred at a single tyrosine residue and steady-state input–output curves remained monotonic. Wild-type signaling proteins frequently carry two or more phosphorylation sites (E_0_ ⇌ E_1_ ⇌ E_2_) or bind substrates through conserved docking grooves that excess active kinase can also occupy non-productively (*c*_dock_ = *m*^∗^*e*^∗^/*K*_*d*_, as in the Erk D-site interaction with Elk-1 [21]). Solving the steady-state mass-action balances of either mechanism under reversible inhibition of the upstream kinase, 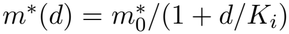 at drug concentration *d*, replaces standard Hill curves with a five-parameter degree-2 rational function of dose (Theorem 3 in Materials and methods; Section S4 in S1 Text):

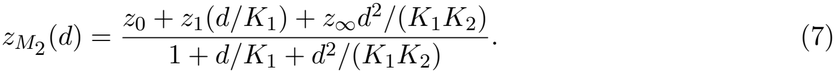

In a two-site distributive cascade where doubly phosphorylated E_2_ exceeds unphosphorylated E_0_ at baseline (*e*_2_(0) > *e*_0_(0)), partial inhibition of the upstream kinase shifts protein from E_2_ into the singly phosphorylated intermediate E_1_, causing *e*_1_(*d*) to increase at low doses before falling at high doses while *e*_2_(*d*) decreases monotonically (Fig 1e). Under D-site docking competition, when basal kinase concentration is high enough to saturate the substrate docking groove, low inhibitor doses relieve non-productive docking blockade and produce a bell-shaped increase in downstream substrate phosphorylation peaking near 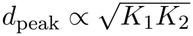 (Fig 1e).

### Relation to retroactivity and propagation across larger networks

In the traditional cascade view of signal transduction, information flows in one direction from upstream kinase to downstream substrate without affecting the state of the upstream enzyme. As shown in studies of retroactivity in biochemical circuits [1, 26, 33–35], binding of a substrate or scaffold imposes a stoichiometric load on the upstream enzyme, much like impedance in an electrical circuit. Equations (3)–(6) show that reversible inhibitors and protein degraders alter this load in fundamentally different ways across an arbitrary covalent-modification network (formalized as Theorem 4 in Materials and methods; Section S5 in S1 Text). Every reversible inhibitor or catalytic rate perturbation leaves the total amount of every protein unchanged, confining steady-state concentration shifts to the conservation subspace *L*Δ*z*_inhib_ = 0. Depleting a target protein alters the conserved total vector *T* itself (*L*Δ*z*_PROTAC_ ≠ 0), so the two steady states remain separated across molecular species even when tuned to equal suppression of a primary substrate.

Eliminating the intermediate enzyme–substrate complexes in a general network of *K* kinases and *Q* phosphatases also clarifies how far local sign predictions propagate (Theorem 4; Section S5 in S1 Text). Whenever the enzyme-sharing graph contains no cycles (a tree topology), a steady-state perturbation to one enzyme alternates strictly in sign with graph distance *d*(*u, v*) as (−1)^*d*(*u,v*)^ for all positive rate constants, verified with zero roundoff error across 300 randomly parameterized 8-enzyme tree networks (Table A in S1 Text and S1 Dataset). When the network contains feedback or parallel cycles with unequal turnover ratios, however, cycle terms enter the elimination equations and can reverse perturbation signs at distances *d* ≥ 3. Simple forward sign rules are therefore reliable within one to two steps of a perturbed kinase (*d* ≤2 ), whereas multi-step feedback pathways require explicit accounting for shared enzyme and phosphatase pools.

### Phosphatase shielding and biphasic dose responses in phosphoproteomic data

According to Eq. (5) and Table 1, an ATP-competitive inhibitor and an allosteric inhibitor of the same kinase should reduce downstream substrate phosphorylation in the same direction while changing protected phosphorylation sites on the target kinase in opposite directions. We tested this in BT-474 breast cancer cells profiled across four biological replicates by Orbitrap SPS-MS3 phosphoproteomics (14,349 Class I phosphosites [17]). All five tested AKT inhibitors reduced 127 shared downstream substrates below 0.67× and relieved inhibitory RAF1 cross-talk to increase ERK1 pT202 (Fig 2a). Across all quantified sites, C-terminal site AKT2 pS458 was the single statistically significant residue with opposite sign between ATP-competitive capivasertib/AZD5363 (1.66 ×, *P* = 0.016) and PH-domain allosteric inhibitor MK-2206 (0.24 ×, *P* = 0.0021; two-sided Welch *P* = 7.08 × 10^−5^), while canonical substrates PRAS40 pT246, FOXO3 pS253, GSK3B pS9, and RPS6KB1 pS389 decreased to the same extent under both compounds (Fig 2a; Note A in S1 Text).

**Fig 2.**
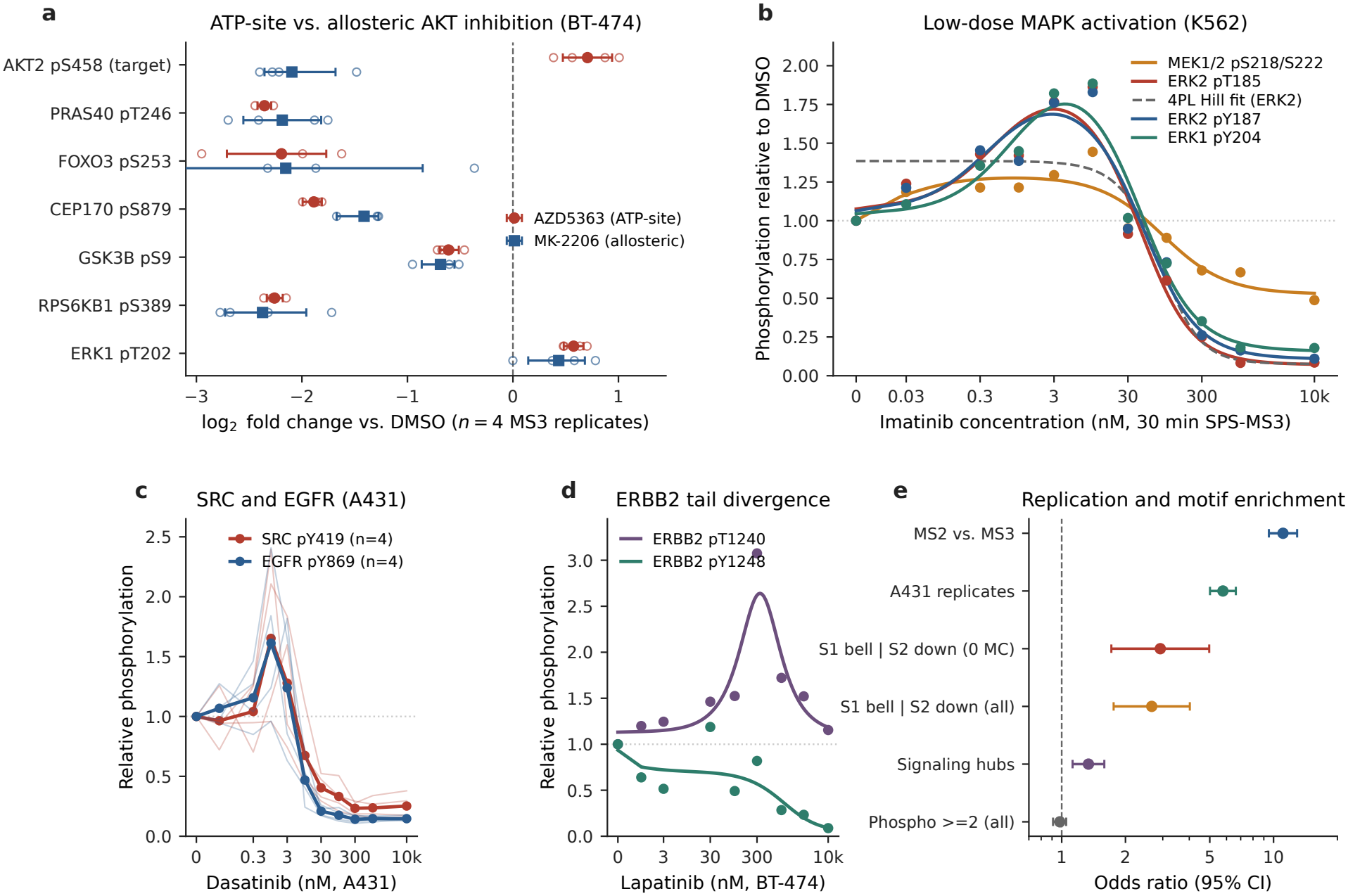
Phosphatase protection and biphasic dose responses in acute human phosphoproteomics. (**a**) Log_2_ fold changes relative to DMSO in BT-474 cells (*n* = 4 SPS-MS3 biological replicates [17]; open circles, individual replicates; filled markers, mean ± 95% CI): ATP-competitive AZD5363 increases target site AKT2 pS458 (1.66×) whereas allosteric MK-2206 decreases it (0.24×, Welch *P* = 7.08 × 10^−5^), while downstream substrates and ERK1 pT202 move together. (**b**) Low-dose bell-shaped phosphorylation across MEK1/2 and ERK1/2 in K562 cells treated for 30 min with imatinib [10], comparing degree-2 rational fits (*M*_2_, Eq. 7, solid) with a four-parameter Hill fit (*M*_1_, dashed); all four profiles were classified as unregulated by monotonic Hill filtering. (**c**) Low-dose increase in SRC pY419 and its substrate site EGFR pY869 across *n* = 4 biological replicates in A431 cells treated for 30 min with dasatinib (thin lines, replicates; filled circles, mean). (**d**) Opposite dose responses on the same zero-missed-cleavage ERBB2 C-terminal tryptic peptide (residues 1239–1255, BT-474 + lapatinib, 2 h): pT1240 increases 3.07× at 300 nM (ΔAIC = +11.5) while autophosphorylation site pY1248 decreases to 0.088× . (**e**) Fisher odds ratios (log scale, 95% CI) for MS2-to-SPS-MS3 platform concordance, A431 replicate recurrence, conditional two-site cascades (singly phosphorylated S1 bell curve given doubly phosphorylated S2 decrease, Theorem 3A), signaling hubs (Theorem 3B), and unconditioned multiply phosphorylated peptides.

To evaluate Eq. (7) across a broad set of drugs and targets, we analyzed 636,253 quality-filtered 8–11-dose phosphopeptide profiles across 47 experiments in the decryptM resource [10] (Materials and methods). Each responsive profile (*N* = 241,700) was fitted to a constant null model (*M*_0_), a four-parameter Hill curve (*M*_1_), and the five-parameter rational function (*M*_2_, Eq. 7). Requiring at least two adjacent interior doses beyond both endpoints, 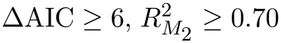, and empirical-Bayes moderated false-discovery rate *q*_mod_ < 0.01 [27] identified 10,453 biphasic phosphorylation curves, comprising 4,520 bell-shaped increases and 5,933 U-shaped decreases (S2 Dataset). When 50,000 noisy monotonic Hill curves were simulated using experiment-matched baseline variances, only one simulated profile passed the same filters (0.12% empirical false-discovery rate). Biphasic profiles were 1.78-fold more frequent in SPS-MS3 experiments (1.95%), which remove precursor co-isolation, than in MS2 experiments (1.09%), confirming that MS2 ratio compression obscures rather than creates non-monotonic curves.

Standard monotonic Hill filtering in decryptM labeled 98.7% (10,312/10,453) of these biphasic responses as unregulated, with median *R*^2^ rising from 0.430 under *M*_1_ to 0.837 under *M*_2_. In BCR–ABL1-positive K562 cells treated for 30 min with imatinib, nanomolar concentrations (3–10 nM) produced a coordinated 1.44–1.89× increase across MEK1/2 pS218/S222, ERK2 pT185/pY187, and ERK1 pY204 before micromolar concentrations suppressed the pathway; all four profiles had been missed by Hill fitting (Fig 2b). Across four biological replicates of A431 carcinoma cells treated for 30 min with dasatinib, conformational opening of SRC at pY419 at 1–3 nM (2.11–2.40×) was accompanied by a matching increase at its direct substrate site EGFR pY869 (1.82–2.41×; Fig 2c). Similarly, in BT-474 cells treated for 2 h with lapatinib, two residues located eight amino acids apart on the same zero-missed-cleavage ERBB2 C-terminal peptide (residues 1239–1255) moved in opposite directions: autophosphorylation site pY1248 fell to 0.088× whereas pT1240 rose 3.07-fold at 300 nM (Fig 2d), ruling out changes in total ERBB2 protein or tryptic digestion efficiency.

Fitted rational parameters generalized across replicates and acquisition methods without refitting. Parameters estimated on K562 imatinib replicates transferred to held-out replicate R3 (*M*_2_ outperformed *M*_1_ on 87.5% of curves, *P* = 0.0135), and *M*_2_ curves fitted solely on MS2 data predicted independent SPS-MS3 measurements of 279 shared peptides better than MS2-fitted Hill curves on 89.3% of peptides (paired *P* = 1.61×10^−52^; Fig 2e). Consistent with the two-site model in Eq. (7), multiply phosphorylated peptides taken as an unconditioned group showed no enrichment for biphasic behavior (OR = 0.98, *P* = 0.55), whereas singly phosphorylated peptides whose doubly phosphorylated sibling on the same sequence decreased monotonically were enriched 2.92-fold for bell-shaped curves (*P* = 3.47 × 10^−5^, including 4E-BP2, Capicua, and p38*α*/MAPK14), alongside modest enrichment on docking hubs (OR = 1.34, *P* = 9.17 × 10^−4^; Fig 2e).

### Collateral pathway sign reversals under AKT, BTK, and CDK6 perturbations

We next examined paired degrader, catalytic inhibitor, and mutant datasets for AKT, BTK, and CDK6 (S3 Dataset) to test the shared-enzyme predictions in Eq. (6) and Table 1.

In MOLT4 leukemia cells [13], the degrader INY-05-040 links the ATP-competitive AKT inhibitor GDC-0068 (ipatasertib) to a CRBN-recruiting ligand. At 4 h, INY-05-040 reduced AKT1 ( −93.8%), AKT2 ( −85.4%), and AKT3 ( −84.0%) as the three most depleted proteins out of 7,428 quantified, while classical CRBN neo-substrates IKZF1/3, ZFP91, and GSPT1 were unaffected (*q* ≥ 0.37; Fig 3a). At 10 h, RNA-seq and transcription-factor activity data showed that INY-05-040 and GDC-0068 both induced canonical FOXO target genes (IRS2 and ERBB3), but produced opposite changes across sterol and cholesterol biosynthesis: GDC-0068 repressed SREBF1/2, MSMO1, and SQLE, whereas AKT degradation induced MSMO1 (Δ*t* = +8.50), INSIG1, LDLR, and SQLE (Fig 3b). Across causal multi-omic networks reconstructed by COSMOS [25], 16.5% (47/285) of shared active nodes had opposite signs under the two treatments. Grouping network nodes by directed path distance *d* from AKT1/2 matched the tree-versus-cycle prediction: local (−1)^*d*^ sign accuracy was high at *d* = 1 (92.3% for GDC-0068, 86.7% for INY-05-040) and *d* = 2 (71.9% and 71.2%), then fell to chance across feedback loops by *d* ≥ 5 (51.6% and 54.4%; Fig 3c). In 5-fold cross-validation using only the signed edges of the GDC-0068 network, accounting for shared-hub sign reversals predicted held-out degrader node signs at 85.7% accuracy (MCC = 0.696), compared with 57.0% (MCC = 0.084) for standard forward sign propagation.

**Fig 3.**
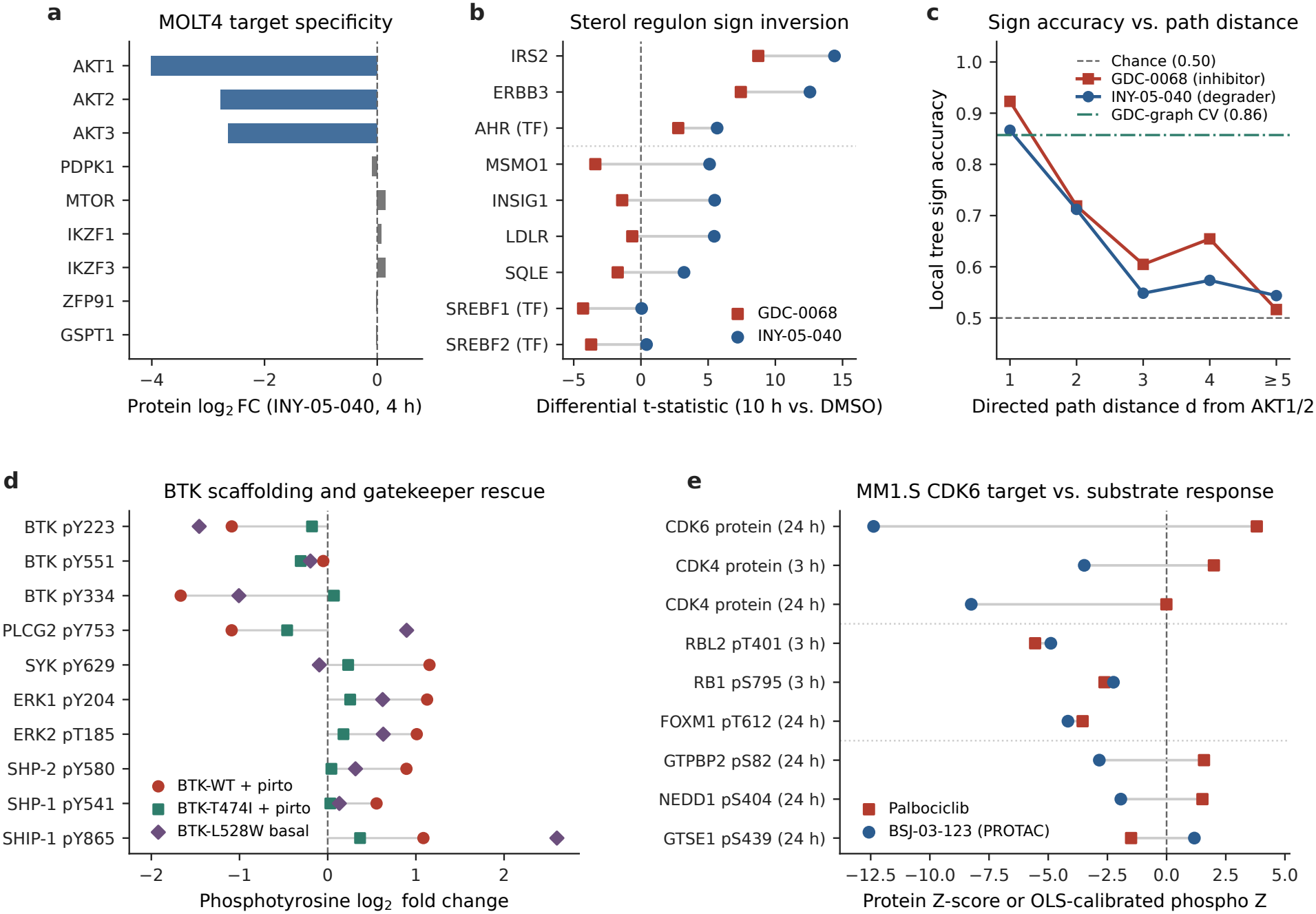
Comparison of protein degradation, catalytic inhibition, and isogenic mutations across AKT, BTK, and CDK6. (**a**) Global proteome log_2_ fold changes in MOLT4 cells after 4 h treatment with 250 nM INY-05-040 (*n* = 7,428 proteins [13]), showing selective depletion of AKT1–3 without loss of CRBN neo-substrates (*q* ≥ 0.37). (**b**) Measured 10 h differential *t*-statistics (RNA-seq and VIPER transcription-factor activity): INY-05-040 and catalytic inhibitor GDC-0068 both activate FOXO targets (above dotted line) but act with opposite sign on the SREBF1/2 sterol regulon (below dotted line). (**c**) Fraction of COSMOS network nodes following the local tree sign rule (−1)^*d*^ as a function of directed path distance *d* from AKT1/2, compared with 5-fold cross-validated sign prediction (0.857) on the GDC-0068-only graph. (**d**) Phosphotyrosine log_2_ fold changes across isogenic wild-type BTK, gatekeeper mutant BTK-T474I, and kinase-dead BTK-L528W lymphoma cells (*n* = 871 unique pY sites [14]): basal L528W scaffolding and the 1 h pirtobrutinib increase across SYK, ERK1/2, and SHP-1/2 are absent in BTK-T474I (0/871 sites at *q*< 0.05). (**e**) MM1.S myeloma CDK6 comparison [16]: opposite target protein changes under degrader BSJ-03-123 (*Z* = −12.38) and palbociclib (*Z* = +3.81) are accompanied by matching 24 h RB1/E2F substrate dephosphorylation (*r* = 0.953) and only 3 discordant sites out of 25,867.

In B-cell lymphoma cells profiled across 871 non-redundant phosphotyrosine sites [14], comparing wild-type BTK, gatekeeper mutant BTK-T474I (which prevents drug binding), and catalytically inactive clinical resistance mutant BTK-L528W separated catalytic activity from protein scaffolding (Fig 3d). Kinase-dead BTK-L528W lost autophosphorylation at pY223 (log_2_ FC = −1.46) but retained upstream phosphorylation at pY551 and increased phosphorylation at 132 B-cell receptor signaling sites relative to wild-type cells, including PLCG2 pY753/pY759, ERK1 pY204, and SHIP-1 pY865. In wild-type cells, 1 h active-site inhibition with pirtobrutinib (1 *µ*M) reduced 319 sites while increasing 154 collateral sites (17.7%), including SYK pY629, ERK1/2, and the shared tyrosine phosphatases SHP-2 pY580 and SHP-1 pY541 (*q* ≤ 5.1×10^−4^). In gatekeeper mutant BTK-T474I, none of the 871 sites changed significantly (0/871 at *q*< 0.05, with significant Drug × Genotype interaction *q*_int_ < 0.05 on 109/154 pirtobrutinib-elevated sites), confirming that the collateral phosphorylation increase requires pirtobrutinib binding within the BTK active site.

The MM1.S multiple myeloma CDK6 dataset (7,460 proteins and 28,194 Class I phosphosites [16]) provides the complementary control where paralog buffering is strong. Degrader BSJ-03-123 depleted CDK6 (*Z* = −12.38) and co-complexed CDK4 (*Z* = −8.25), whereas catalytic inhibitor palbociclib stabilized CDK6 (*Z* = +3.81) and CDK4 (*Z* = +2.00 at 3 h; Fig 3e). Downstream, however, RB1 and E2F substrate dephosphorylation agreed closely between the two compounds (*r* = 0.953 at 24 h), and after calibrating proteome and phosphoproteome *Z*-score scales across 25,867 matched sites, only 3 sites (0.01%) differed in sign at 24 h (Fig 3e; Materials and methods).

Degrading a kinase via CRBN and the proteasome therefore does not by itself alter collateral pathways; sign reversals track the extent of shared phosphatase and scaffold sequestration across the three systems (BTK 17.7% > AKT 16.5% ≫ MM1.S CDK6 0.01%).

### Comparison of catalytic AKT inhibition and protein degradation across 302 cancer cell lines

To test whether these signaling differences alter cell survival across diverse genetic backgrounds, we analyzed 25,254 Day-0-normalized Growth Inhibition (GI) wells from a 144-h screen comparing ipatasertib, INY-03-041, and INY-05-040 across 302 human cancer cell lines [13, 22] (S4 Dataset). On the Day-0 NCI-60 scale, GI = 0.5 corresponds to 50% growth inhibition, GI = 1.0 corresponds to complete cytostasis, and GI > 1.0 indicates net cell loss below the initial seeding density. Across the nine tested concentrations, ipatasertib failed to reach GI_50_ by 10 *µ*M in 55.9% of cell lines, while both amphiphilic PROTACs showed a sharp non-specific jump in toxicity between 3.33 *µ*M and 10 *µ*M (+0.79 and +1.13 GI units compared with +0.14 for ipatasertib; open circles in Fig 4a). We therefore restricted all comparisons to selective concentrations ≤ 1.11 *µ*M and ≤ 3.33 *µ*M.

Within these selective concentration windows, AKT degradation killed tumor cells that catalytic inhibition only arrested. At 370 nM, ipatasertib caused net cell death in 0 of 302 lines, whereas INY-05-040 caused net cell death in 28 lines (9.3%, Fisher *P* = 3.87×10^−9^; Fig 4b). At 1.11 *µ*M, INY-05-040 produced greater growth inhibition than ipatasertib in 86.1% (260/302) of cell lines (paired *P* = 6.4×10^−38^). At 3.33 *µ*M, INY-05-040 converted 128 ipatasertib-cytostatic lines into net cell death (145/302 versus 17/302, with no conversions in the opposite direction; Fisher *P* = 1.31×10^−34^), including lines wild-type for PIK3CA, PTEN, and AKT1 (54.9% versus 5.3%).

Across 295 cell lines mapped to DepMap, sub-micromolar degrader gain over ipatasertib was uncorrelated with cell doubling time (*P* = 0.41) and CRBN mRNA expression (*P* = 0.97), but correlated negatively with the multidrug efflux transporter ABCB1 (*r* = −0.341, *P* = 4.9×10^−9^; Fig 4d). Adjusting for ABCB1 expression uncovered a positive correlation between degrader gain and DepMap Chronos pan-AKT genetic dependency (*r* = +0.259, *P* = 8.0×10^−5^). Testing 139 RPPA markers [20] and 4,486 proteins measured independently in both Sanger ProCan DIA-MS [18] and Broad CCLE TMT-MS [19] identified 209 baseline proteins that replicated at *P*< 0.05 with matching sign in both mass-spectrometry cohorts (Table 2; S5 Dataset). Positive predictors of degrader advantage included baseline phosphorylated Akt (pT308 and pS473), phosphorylated TSC2 (pT1462), pro-apoptotic Bim, the endogenous PP2A-B55 stoichiometric inhibitor ENSA [23] (meta-analysis FDR = 2.45 ×10^−4^), and the sterol-pathway enzyme lanosterol synthase (LSS, FDR = 2.45×10^−4^), consistent with the 10 h sterol pathway sign reversal observed in Fig 3b. Conversely, receptor tyrosine kinase and integrin survival proteins (ANXA1, TGM2, and ITGB1) predicted resistance to AKT degradation (Fig 4d). In nested 5-fold Ridge cross-validation (*N* = 280; Table 2), out-of-sample Pearson correlation increased from +0.369 using somatic genotype and doubling time alone (M0) to +0.496 when adding ABCB1 (M1) and +0.537 when adding inside-fold signaling proteins (M2B, paired bootstrap *P* = 0.001; Fig 4c), while binary classification of cytostatic-to-cytotoxic conversion improved from ROC-AUC 0.550 for tissue lineage alone to 0.629 (*P* = 0.001).

**Table 2.** Replicated baseline predictors and nested 5-fold cross-validation of pan-cancer AKT degrader gain over catalytic inhibition.

| **Biomarker or model** | **Cohort (*N*)** | **Correlation (95% CI)** | ***P* or FDR** | **Biological role** |
|---|---|---|---|---|
| ENSA (*α*-endosulfine) | ProCan (176), TMT (152) | *r* = +0.275, +0.281 (*Z* = +5.09) | FDR = 2.45 × 10<sup>−4</sup> | Endogenous PP2A-B55 inhibitor |
| LSS (lanosterol syn-thase) | ProCan (189), TMT (152) | *r* = +0.228, +0.325 (*Z* = +5.07) | FDR = 2.45 × 10<sup>−4</sup> | Cholesterol biosyn-thesis |
| Akt pT308, TSC2 pT1462 | CCLE RPPA (265) | *r* = +0.290, +0.288 (pS473 +0.252) | FDR ≤ 9.3 × 10<sup>−4</sup> | Basal phosphory-lated AKT pool |
| Bim (BCL2L11) | CCLE RPPA (265) | *r* = +0.208, +0.199 | FDR = 0.010 | Pro-apoptotic BH3 protein |
| ANXA1, TGM2, ITGB1 | ProCan, TMT, RPPA | TMT *r* = −0.475, −0.422, −0.259 | FDR ≤ 1.27 × 10<sup>−3</sup> | Parallel RTK and integrin survival |
| Model M0 (Geno-type + DT) | DepMap (280) | OOS *r* = +0.369 [0.258, 0.475] | *P* = 1.8 × 10<sup>−10</sup> | PI3K/PTEN/AKT status + division |
| Model M1 (+ABCB1, E3) | DepMap (280) | OOS *r* = +0.496 [0.407, 0.571] | Δ*r* *P* = 0.001 | Multidrug efflux ad-justment |
| Model M2B (+In-fold omics) | DepMap (280) | OOS *r* = +0.537 [0.445, 0.614] | Δ*r* *P* = 0.001 | Baseline signaling proteome |
| Lineage model L2B vs. L0 | DepMap + 12 lineages | ROC-AUC: 0.550 → 0.629 | ΔROC *P* = 0.001 | Cell death predic-tion beyond lineage |

**Fig 4.**
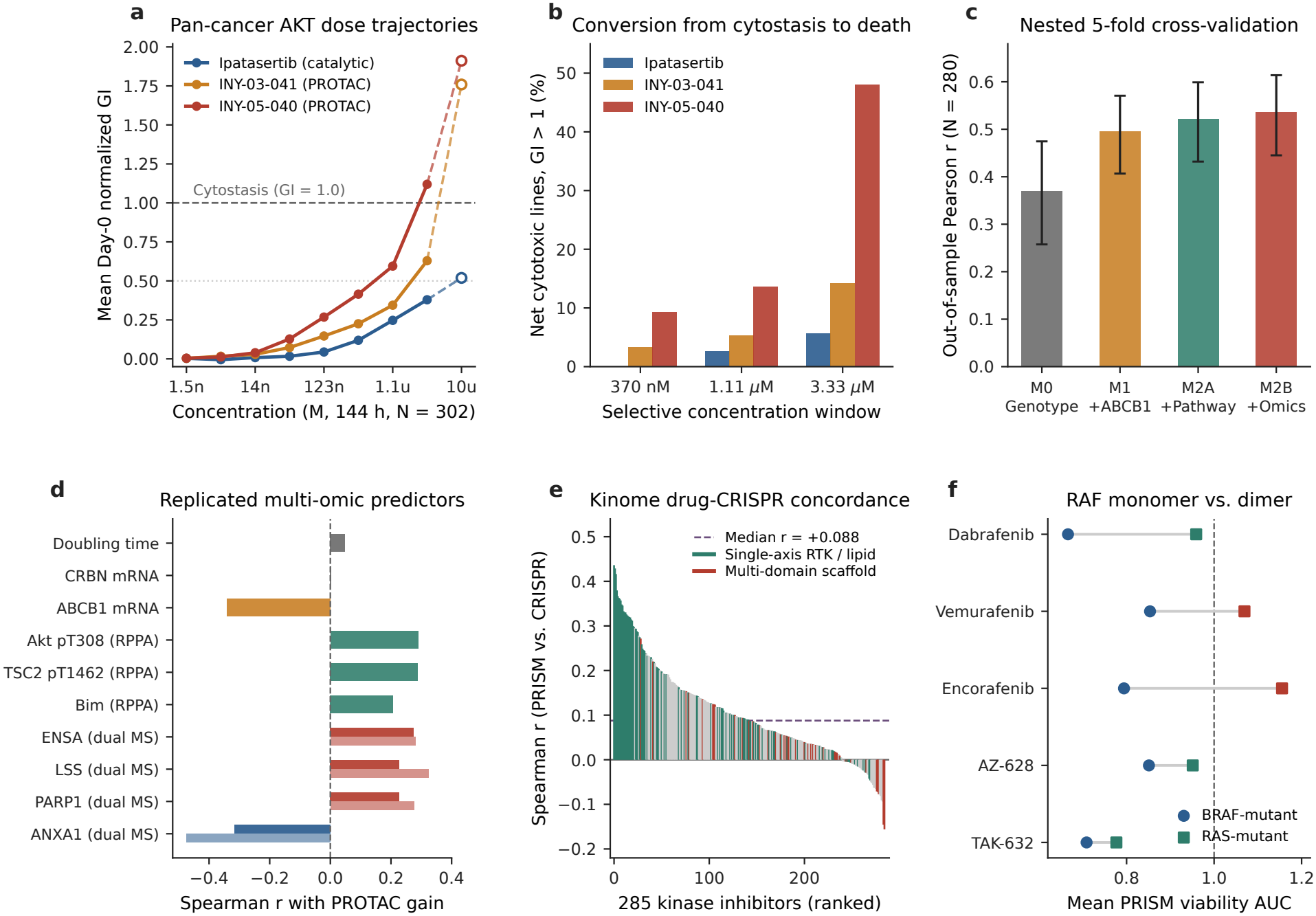
Conversion from cytostasis to cell death, replicated multi-omic predictors, and kinome-wide drug–CRISPR correlation. (**a**) Mean Day-0-normalized Growth Inhibition (GI) across 302 cancer cell lines (25,254 wells, 144 h [13]) for catalytic inhibitor ipatasertib and degraders INY-03-041 and INY-05-040; open circles mark the excluded 10 *µ*M dose, and GI > 1.0 indicates net cell death below seeding density. (**b**) Percentage of cell lines showing net cell death (GI > 1.0) at selective doses (370 nM, 1.11 *µ*M, and 3.33 *µ*M). (**c**) Out-of-sample Pearson correlation (mean ± 95% bootstrap CI, *N* = 280) across nested 5-fold Ridge cross-validation models M0 (genotype and doubling time), M1 (+ABCB1 and E3 ligase subunits), M2A (+canonical pathway panel), and M2B (+inside-fold signaling omics). (**d**) Spearman correlations with sub-micromolar degrader gain across confounders, CCLE RPPA (*N* = 265), and two independent mass-spectrometry cohorts (dark bars, Sanger ProCan DIA-MS; light bars, Broad CCLE TMT-MS). (**e**) Ranked Spearman correlations between PRISM drug sensitivity (1−AUC) and primary-target Chronos CRISPR essentiality across 285 selective kinase inhibitors (*N* ≥ 200 lines each; median *r* = +0.088). (**f**) Mean PRISM viability AUC in BRAF-mutant versus RAS-mutant cell lines across monomer-selective (dabrafenib, vemurafenib, encorafenib) and dimer-active (AZ-628, TAK-632) RAF inhibitors.

### Comparison of kinase inhibitors and CRISPR knockouts across the human kinome

Finally, we compared small-molecule sensitivity against primary-target Chronos CRISPR knockout scores across all 285 selective kinase inhibitors in the PRISM Secondary screen whose annotated targets lie wholly within the 535-gene human kinome (*N* ≥ 200 overlapping cell lines per compound across 76 primary target kinases [11, 12]; S6 Dataset). Across the kinome, correlation between catalytic inhibition and gene deletion was low: median Spearman *r* was +0.088 (interquartile range [+0.033, +0.157]), with 72.3% (206/285) of compounds below *r* = 0.15 and 15.8% (45/285) showing negative correlation (Fig 4e). Classifying target kinases by domain architecture supported a direct role for non-catalytic scaffolding. Inhibitors of single-axis catalytic receptor tyrosine and lipid kinases (*N* = 97, including EGFR, ERBB2, FGFR1–4, ALK, and PIK3CA; mean *r* = +0.161) correlated with CRISPR deletion more than three-fold better than inhibitors of multi-domain scaffold kinases (*N* = 41, including PTK2/FAK, IGF1R, GSK3, SYK, and JAK/SRC; mean *r* = +0.046, two-sided Welch *P* = 1.01×10^−8^), whose FERM, FAT, SH2, and SH3 interaction domains remain present during active-site blockade.

Specific kinase families within PRISM illustrate how complex conformation and paralog abundance modify this comparison. For RAF (Fig 4f), monomer-selective inhibitors vemurafenib and encorafenib inhibited BRAF-mutant lines but increased viability above DMSO control (AUC > 1.0) in 44.6% and 54.5% of RAS-mutant lines, whereas pan-RAF inhibitor AZ-628 reduced proliferation (*P* = 1.8 × 10^−7^) and symmetric Type-II dimer inhibitor TAK-632 eliminated paradoxical growth (0.0% of lines with AUC > 1.0, *P* = 2.3 × 10^−46^). For mTOR, allosteric rapalogs tracked knockout of the mTORC1 scaffold RPTOR (*r* = +0.21 to +0.22) and correlated positively with baseline ribosomal pS6 (*r* = +0.103), whereas ATP-competitive mTOR inhibitors lost RPTOR selectivity and reversed the pS6 relationship (*r* = −0.060 to −0.075). Across RB1-intact cell lines, the baseline log_2_(CDK6/CDK4) protein ratio correlated strongly with the difference between CDK6 knockout and catalytic CDK4/6 inhibition in both ProCan DIA-MS (*r* = +0.36 to +0.38, *P* ≤ 5.1 ×10^−7^) and CCLE TMT-MS (*r* = +0.46 to +0.57, *P* ≤ 1.2 × 10^−14^) [30, 31], accounting for why CDK4-buffered MM1.S myeloma cells showed concordant downstream signaling in Fig 3e whereas CDK6-high solid tumors respond selectively to CDK6 degradation [15, 30].

## Discussion

Reverse-engineering algorithms and target-validation screens commonly treat signaling proteins as simple nodes connected by activating or inhibitory edges, assuming that any intervention directed against a kinase merely lowers its activity along those edges. Extending our earlier in vitro study of single covalent-modification cycles [1], the mass-action analysis presented here shows why different perturbations to the same kinase often lead to opposite conclusions in intact cells. A reversible inhibitor leaves total protein concentration unchanged (*L*Δ*z*_inhib_ = 0) and accumulates drug-bound kinase complexes that can protect phosphorylation sites from phosphatases and sequester shared phosphatases or scaffolds. A protein degrader or genetic knockout removes the polypeptide itself (*L*Δ*z*_PROTAC_ ≠ 0) and releases its binding partners [1, 26, 33–35]. Target hyperphosphorylation under ATP-competitive AKT inhibitors [2, 3], nanomolar MAPK activation under kinase inhibitors [4, 5], persistent signaling by kinase-dead BTK-L528W [14], and low drug–CRISPR correlation across multi-domain scaffold kinases [12, 24] all follow from these stoichiometric conservation laws. To avoid misinterpreting chemical and genetic perturbation screens, quantitative analysis pipelines can be extended in several practical ways. In dose-resolved phosphoproteomics [10], fitting the five-parameter rational function *M*_2_ (Eq. 7) alongside monotonic Hill curves recovers over ten thousand bell-shaped and U-shaped trajectories caused by two-site distributive intermediate accumulation and relief of autoinhibition or docking competition. In therapeutic modality selection, degraders offer a clear mechanistic advantage over catalytic inhibitors when the target undergoes active-site phosphatase protection (as in AKT within ENSA-high, PP2A-limited, sterol-dependent cells), scaffolds non-catalytic complexes (BTK-L528W and PTK2/FAK), or dominates an asymmetric paralog ratio (high log_2_(CDK6/CDK4)), whereas catalytic inhibitors remain well suited to single-axis catalytic oncogenes (EGFR, ERBB2, ALK, and PIK3CA) and avoid ABCB1-mediated PROTAC efflux. Similarly, network inference methods applied to perturbation omics [13, 25] should not extrapolate local forward sign rules beyond two steps (*d* ≤ 2) in pathways with feedback cycles unless shared enzyme and phosphatase pools are represented explicitly.

Several limitations of our model and empirical analyses should be noted. Equations (1)–(8) describe deterministic, well-mixed reaction kinetics and rapid drug-washout boundary layers; spatial compartmentalization, membrane recruitment kinetics, single-cell stochasticity, and in vivo tissue pharmacokinetics are not modeled explicitly. In pan-cancer viability screens, cellular drug transport (such as ABCB1 efflux below 3.33 *µ*M) and non-specific PROTAC toxicity at 10 *µ*M sit on top of intracellular reaction stoichiometry and must be controlled before interpreting pathway biomarkers. High-dose (1–10 *µ*M) U-shaped curves in decryptM also reflect a mixture of feedback relief and off-target engagement of secondary kinases governed by the same rational dose–response algebra. Finally, because all datasets analyzed here come from established human cell lines, prospective experiments in patient-derived organoids and clinical tumor samples treated with matched inhibitors and degraders will be required to test clinical cutoffs for ENSA, LSS, and CDK6:CDK4 protein ratios.

## Materials and methods

### Details of the mathematical model and theorems

Consider a general covalent-modification network composed of *K* kinases, *Q* phosphatases, and *R* substrate modification cycles governed by mass-action kinetics

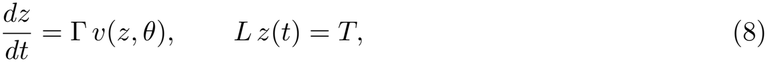

where 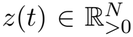 is the concentration vector of all free and complexed species, Γ is the stoichiometric matrix, *v*(*z, θ*) is the vector of elementary mass-action rates, and *L* (*L*Γ = 0) is the moiety conservation matrix fixing the vector *T* of total protein abundances. Any steady-state concentration vector is obtained by setting the right-hand sides of Eq. (2) or Eq. (8) to zero subject to the conservation equations (Eq. 3). Complete step-by-step proofs of Lemma 1 and Theorems 1–4 below are provided in Sections S1–S5 in S1 Text.

#### Theorem 1 and Corollary 1b (Phosphatase protection and washout overshoot)

For all positive rate constants and conserved totals (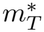, *e*_*T*_, *p*_*T*_ ) in Eqs. (2)–(4), increasing total inhibitor *i*_*T*_ strictly decreases free active kinase *m*^∗^ and phosphorylated substrate *y* (*∂y/∂i*_*T*_ < 0), while measured target kinase phosphorylation *x* obeys Eq. (5). Under complete protection (*β*_*I*_ = 0), *∂x*/*∂i*_*T*_ > 0 at all doses; under partial protection (1 + *e*_*T*_ /*K*_*M*_ )^−1^ <*β*_*I*_/*β*< (1 + *χ*(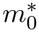))^−1^, *x*(*i*_*T*_ ) is bell-shaped; under allosteric blockade (Δ*α*< 0) or target depletion 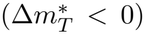, both *x* and *y* decrease. Rapid washout of a fast-dissociating protected inhibitor (*k*_off_ ≫ *β*) produces a transient overshoot max_*t*>0_ *y*(*t*) > *y*_basal_ that cannot occur during monotonic resynthesis after target depletion.

#### Theorem 2 and Theorem 2b (Shared-kinase and shared-phosphatase sign reversal)

In the two-branch conservation balance of Eq. (6), suppressing primary output (Δ*y*_1_ < 0) by depleting E_1_ (Δ*e*_1,*T*_ < 0) gives Δ*m*^∗^ > 0, Δ*y*_2_ > 0, Δ*x*< 0, whereas slowing catalysis (Δ*ξ*_1_ < 0) or trapping 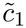 (Δ*i* > 0) gives Δ*m*^∗^ < 0, Δ*y*_2_ < 0, Δ*x* > 0. Symmetrically, when 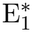 and 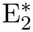 compete for a limiting phosphatase P, depleting E_1_ increases free P and lowers *y*_2_, whereas accumulating phosphatase-bound 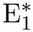 lowers free P and raises *y*_2_, in proportion to basal occupancy 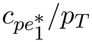.

#### Theorem 3 (Rational dose–response curves)

Under reversible inhibition of an upstream kinase 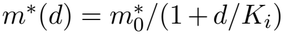, both a two-site distributive cascade (E_0_ ⇌ E_1_ ⇌ E_2_, Theorem 3A) and D-site docking competition (*c*_dock_ = *m*^∗^*e*^∗^/*K*_*d*_, Theorem 3B) obey the five-parameter degree-2 rational function *M*_2_(*d*) in Eq. (7). Singly phosphorylated *e*_1_(*d*) rises at low drug doses whenever *e*_2_(0) > *e*_0_(0), and docking-competent output rises at low doses whenever 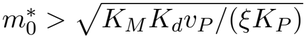.

#### Theorem 4 (Conservation subspaces and network sign propagation)

In Eq. (8), every reversible inhibitor or rate perturbation satisfies *L*Δ*z*_inhib_ = 0, whereas depleting target moiety *a* by Δ*T*_*a*_ > 0 gives *L*Δ*z*_PROTAC_ = −Δ*T*_*a*_**e**_*a*_ ≠ 0, implying ∥ Δ*z*_PROTAC_ −Δ*z*_inhib_ ∥ _1_ ≥ Δ*T*_*a*_ > 0 even at matched suppression of any primary readout. After eliminating the 4*R* substrate species, conjugating the reduced (*K* + *Q*) × (*K* + *Q*) enzyme Jacobian *J* by *S* = diag(+*I*_*K*_, −*I*_*Q*_) yields a Z-matrix 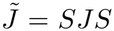. When the enzyme-sharing graph is a tree, Schur-complement induction from the leaves proves that 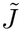 is an irreducible nonsingular M-matrix (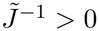 entrywise [28]), so (*J* ^−1^)_*uv*_ has strict sign (−1)^*d*(*u,v*)^; networks with unbalanced cycles admit sign reversals at *d* ≥ 3.

Closed-form derivatives were checked against exact 8 × 8 and (*K* + *Q*) × (*K* + *Q*) Gaussian elimination over arbitrary-precision rational numbers (`fractions.Fraction` in Python 3, zero floating-point roundoff) across 1,000 random prime-ratio steady states for Theorem 2, 300 random 8-enzyme trees, and an explicit *K*_4,4_ cyclic network for Theorem 4, supplemented by 10,000 log-uniform Monte Carlo sweeps across 10^−3^ to 10^3^ (`theory/verify_theorems.py`; Table A in S1 Text and S1 Dataset).

### Analysis of acute phosphoproteomic and dose–response datasets

For PRIDE dataset PXD021836 (BT-474 breast cancer cells, TMT6 Orbitrap SPS-MS3, *n* = 4 biological replicates [17]), MaxQuant `Phospho (STY)Sites.txt` was filtered to Class I phosphosites (localization probability ≥ 0.75, no reverse or contaminant entries, complete reporter channels; *n* = 14,349) and normalized by per-replicate channel sums; log_2_ fold changes relative to DMSO for AZD5363 and MK-2206 were compared by two-sided Welch’s *t*-test. For decryptM (PRIDE PXD037285, 21 phosphoproteome archives [10]), filtering removed 179,602 unmodified peptides, 118,808 identifications with PEP > 0.01 or Andromeda score < 40, 10,573 low-signal rows, three 4-dose experiments (36,594 rows), and 184 profiles with fewer than 8 doses or missing DMSO controls, leaving 636,253 curves across 47 experiments (410,493 SPS-MS3 and 225,760 MS2). Responsive curves (*N* = 241,700) were fitted to *M*_0_ (*k* = 1), four-parameter Hill *M*_1_ (*k* = 4, slope *h* ∈ [0.3, 6.0]), and five-parameter rational *M*_2_ (*k* = 5, Eq. 7) by separable Golub–Pereyra variable projection [29] over multi-start (log_10_ *K*_1_, log_10_ *K*_2_) grids refined by Nelder–Mead simplex optimization. Biphasic calls required paired-endpoint anchoring, at least two adjacent interior doses ≥ 1.20× beyond both endpoints, observed excursion ≥ 1.35×, fitted excursion ≥ 1.25×, Δ 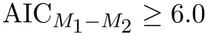, 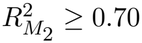, nested *F*-test *P*< 0.05, and empirical-Bayes moderated [27] Benjamini–Hochberg *q*_mod_ < 0.01 (*d*_0_ = 15 anchored to experiment-specific baseline variance), evaluated against 50,000 parametric Hill null simulations.

### Analysis of paired degrader, inhibitor, and mutant datasets

Public archives lacking channel-to-treatment metadata (PRIDE PXD019585) were excluded (Note B in S1 Text). For AKT (Zenodo 10510991, OSF 3ay2w, and PRIDE PXD036614 [13]), MOLT4 4 h TMT11-MS3 global proteomics (7,428 proteins), 10 h limma RNA-seq (12,616 transcripts), 10 h DoRothEA VIPER transcription-factor activities (224 factors), and 24 h LC–MS metabolomics were analyzed together with 11 INY-05-040 and 8 GDC-0068 CPLEX integer-linear-programming COSMOS network runs (mipGAP ≤ 5% [25]); 50-repeat 5-fold cross-validation predicted held-out INY-05-040 node signs (*n* = 256) using only the 1,011 signed edges of the GDC-0068 network. For BTK (PRIDE PXD039012 [14]), TMTpro 16-plex anti-phosphotyrosine peptide groups (958 rows across isogenic BTK-WT, T474I, and L528W with or without 1 h 1 *µ*M pirtobrutinib) were summed at the raw reporter-ion level into 871 unique pY sites (channel-sum CV = 0.57%) and tested by empirical-Bayes moderation (*d*_0_ = 4.66), two-way Drug × Genotype interaction models, and all six disjoint replicate splits. For CDK6 (PRIDE PXD021265 [16]), separate global proteome and IMAC phosphoproteome *Z*-score scales across 25,867 matched Class I sites in MM1.S cells were calibrated by arm-specific ordinary least squares 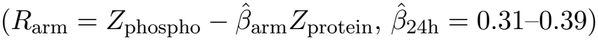.

### Analysis of pan-cancer growth inhibition, proteomics, and CRISPR datasets

Raw Day-0-normalized proliferation wells (25,254 wells across 302 cell lines and 9 concentrations from 1.52 nM to 10 *µ*M, 144 h, OSF us45v [13, 22]) were integrated across selective concentration windows ≤ 1.11 *µ*M (Doses 1–7) and ≤ 3.33 *µ*M (Doses 1–8), excluding Dose 9 (10 *µ*M). Cell lines were matched across DepMap Public 24Q2 (Figshare+ 25880521 [11]) and Sanger Cell Model Passports (295 unique ModelIDs, zero duplicates). Sub-micromolar degrader gain (ΔGI_≤1.11 *µ*M_) was adjusted for ABCB1 expression by ordinary least squares prior to testing against Chronos CRISPR dependency (*N* = 226), 139 non-Caution CCLE RPPA antibodies (*N* = 265 [20]), and 4,486 shared proteins across Sanger ProCan DIA-MS (*N* = 948 [18]) and Broad CCLE TMT10-MS3 (*N* = 375 [19]) combined by sample-size-weighted Stouffer *Z* meta-analysis. Out-of-sample prediction (*N* = 280) used 10-repeat 5-fold nested Multi-Block Ridge Cross-Validation (`seed = 20261113`, 1,000 paired bootstraps) with imputation, standardization, inner 4-fold block penalty tuning (*λ*_*b*_ ∈ {0.5, 2, 10, 30, 100, 300, 1000}), and feature ranking restricted strictly inside outer training folds (`audit_step2c_independent.py`). Kinome-wide drug–CRISPR comparisons evaluated all 285 PRISM Secondary compounds (Figshare 20564034 [12]) whose annotated targets lie inside the 535-gene HGNC human kinome with *N* ≥ 200 overlapping Chronos cell lines.

### Use of AI tools

Google Antigravity running Gemini 4 (Gemini 4 Argon; Google) was used to assist with Python 3 code development for symbolic verification and statistical analysis scripts and with manuscript editing. No generative AI image or graphics tools were used; all figures were plotted directly from analytical equations and empirical data tables using Python `matplotlib (figures/make_figures.py)`. All mathematical derivations, scripts, and numerical results were verified against exact rational arithmetic and the primary public datasets by the author, who takes sole responsibility for the manuscript.

### Data and code availability

All primary datasets are publicly available from their original repositories: PRIDE accessions PXD021836, PXD037285, PXD036614, PXD039012, and PXD021265; Zenodo record 10510991; OSF projects 3ay2w, mx4u3, and us45v; Figshare deposits 25880521 (DepMap Public 24Q2) and 20564034 (PRISM Secondary 20Q2); Sanger Cell Model Passports (ProCan-DepMapSanger DIA-MS); and DepMap Portal (Broad CCLE TMT10-MS3 and RPPA 19Q3). Processed tables (S1–S6 Datasets), exact rational verification scripts (`theory/verify_theorems.py`), curve-fitting and cross-validation scripts (`analysis/`), independent audit checks (`audit_step2c_independent.py`), and figure-generation code (`figures/make_figures.py`) are openly available at https://github.com/PrabakaranLab/stoichiometric-modality-discordance.

## Acknowledgments

I am grateful to Dr. Ruchi Chauhan for initiating the discussions that inspired this follow-up study, and to Google for a complimentary Google Antigravity grant under which the simulations and computational analyses were performed.

## Author contributions

S.P. conceived the study, derived the analytical results, performed the computational and statistical analyses, and wrote the manuscript.

## Supporting information

**S1 Text. Mathematical proofs and methodological control notes**. Step-by-step proofs of Lemma 1 and Theorems 1–4 (Sections S1–S5), exact rational (ℚ) and Monte Carlo verification summary (Table A), and methodological notes for acute phosphoproteomics, paired degrader and inhibitor datasets, and pan-cancer Day-0 GI modeling (Notes A–C).

**S1 Dataset. Exact rational and Monte Carlo verification results**. Arbitrary-precision rational (ℚ) Gaussian elimination results and 10,000-trial Monte Carlo steady-state sweeps for Theorems 1–4 (`S1_Dataset.xlsx`).

**S2 Dataset. Biphasic phosphopeptide dose–response curves in decryptM**. Fitted *M*_0_, four-parameter Hill (*M*_1_), and five-parameter rational (*M*_2_) parameters, ΔAIC, *R*^2^, and moderated BH-FDR *q*-values for all 10,453 biphasic curves across 47 decryptM experiments (`S2_Dataset.xlsx`).

**S3 Dataset. Paired degrader, inhibitor, and mutant tables for AKT and BTK**. Two-sheet workbook containing (i) MOLT4 AKT INY-05-040 versus GDC-0068 differential *t*-statistics and COSMOS directed path distances (*n* = 285) and (ii) non-redundant B-cell lymphoma BTK-WT, T474I, and L528W phosphotyrosine statistics and 2 × 2 Drug × Genotype interaction tests (*n* = 871) (`S3_Dataset.xlsx`).

**S4 Dataset. Pan-cancer 302-cell-line AKT Day-0 Growth Inhibition integrals and DepMap annotations**. Dose-resolved Day-0 GI integrals across selective windows (≤ 1.11 *µ*M and ≤ 3.33 *µ*M), doubling times, somatic PI3K/PTEN/AKT mutations, ABCB1 expression, and Chronos AKT1/2/3 dependency scores (`S4_Dataset.xlsx`).

**S5 Dataset. Replicated baseline protein predictors of AKT degrader gain**. All 209 baseline proteins replicating at *P*< 0.05 with identical sign in both Sanger ProCan DIA-MS and Broad CCLE TMT-MS, ranked by sample-size-weighted Stouffer meta-analysis FDR (`S5_Dataset.xlsx`).

**S6 Dataset. Kinome-wide 285-drug versus CRISPR correlation and modality comparisons**. Two-sheet workbook containing (i) Spearman correlations between PRISM drug sensitivity and primary-target Chronos CRISPR dependency across 285 selective kinase inhibitors (*N* ≥ 200 lines each) and (ii) pan-cancer RAF, mTOR, and CDK4/6 comparisons (`S6_Dataset.xlsx`).

